# Seasonal and weather-related patterns of bat activity highlight periods of potential collision risk in a tropical wind farm

**DOI:** 10.64898/2026.12.23.776420

**Authors:** Sreejith Jayakumar, Ashwin Viswanathan, Rohit Chakravarty

## Abstract

Tropical countries are rapidly emerging markets for wind energy. India has the fourth largest installed wind energy capacity in the world and is set to double its capacity by 2030. We however, know little about the impacts of wind farms on biodiversity in India. Studies around the world suggest that birds and bats are killed by rotating turbine blades but very little is known about seasonal variation in collision risk and if the presence of turbines affects habitat selection. In India, there is some understanding of the impacts of turbines on birds but none on bats. Due to their elusive and nocturnal habits, bats especially present a significant knowledge gap that impairs conservation and mitigation planning. To address this, we monitored and compared bat activity (as an indicator of mortality risk) near and away from wind turbines across dry and wet seasons in one of India’s oldest wind farms situated in the northern Western Ghats. Our results suggest bats are most active near wind turbines during warm nights in the wet season, when they may also be most prone to collision. Species richness was higher in the wet season, driven by the occurrence of certain species only in that season. We found that the reduced activity of bats near wind turbines in the dry season was due to the reduced activity of forest edge species near turbines during that season. Wind speed and time since sunset were associated with reduced bat activity across seasons, but temperature had a strong positive effect only during the wet season. To our knowledge, this is the first study to monitor bat activity in any Indian wind farm. Our findings provide important directions for prioritising mortality assessments and mitigation when bats are most active during warm nights in the wet season, which is also the nursing period for most Indian bat species. Our findings also indicate that certain bats may not be using turbine areas during the dry season and we encourage further research to understand the mechanisms. We emphasise the need for more multi-season standardised monitoring across the tropics as wind energy development accelerates.

## Introduction

Global renewable energy infrastructure is developing at a rapid rate to meet the COP 28 goals of significantly reducing carbon emissions while ensuring energy availability for our large population (Renewable Energy Agency & Renewables Alliance, 2023). Current global renewable energy capacity has therefore, already reached a total capacity of 4448 GW, with solar and wind energy contributing 96.6%. The year 2024 alone saw an increase of 113GW of wind energy capacity in the world (IRENA, 2025). There is growing evidence that flying animals like birds and bats are both negatively impacted by wind turbines (Kunz et al., 2007; Thaxter et al., 2017; Tolvanen et al., 2023; Voigt et al., 2024). In fact, wind energy is considered the leading cause of bat mortality worldwide (O’Shea et al., 2016; Voigt et al., 2024), either directly due to collision with wind turbines (Cryan & Barclay, 2009), or indirectly through habitat loss and behavioural changes (Millon et al., 2018). Over 30,000 bats are estimated to be killed annually in the United Kingdom and Canada whereas over 15,00,000 are estimated to be killed in the United States (Labuzzetta et al., 2026; Voigt et al., 2019, 2024; Zimmerling & Francis, 2016;). Such high mortality can cause population declines (Barclay & Harder, 2003) and also lead to the loss of trophic interactions and vital ecosystem services provided by the bats (Scholz & Voigt, 2022).

Bat mortality varies across space and time. Studies from temperate areas that experience pronounced seasonality show that bat mortality peaks during migration in spring and autumn (Cryan & Brown, 2007; Guest et al., 2022; Schuster et al., 2015). The weather conditions linked to turbine-related mortality include low wind speeds, high temperature and low relative humidity (Amorim et al. 2012; Arnett et al., 2015; Furey et al., 2026; Young et al., 2011). In fact, bats are less active at high windspeeds near wind turbines (Minderman et al., 2012) and Arnett et al. (2008) reported that 82-85% of bat mortality correlates with low wind speeds in the USA. While mortality is estimated by searching for carcasses under turbines following standard protocols, carcasses are usually very hard to detect even by trained observers (Mathews et al., 2013). However, several studies have found a correlation between the level of bat activity and the level of mortality suggesting that monitoring bat activity may serve as a reliable proxy for collision risk (Amorim et al. 2012; Peterson et al. 2021; Sivault et al. 2026).

Aside from abiotic factors, collision risk is also governed by the foraging strategies and habitat selection of different species. Bats that disperse long distances or forage in open habitats are known to have the highest collision risks and fatalities because their flight heights overlap with the rotor-swept zone (Harriss & Turbill, 2026; Rydell et al. 2010a; Thaxter et al. 2017; Voigt et al. 2024). Species that forage within vegetation (narrow space foragers) are typically considered at lower risk due to lower direct exposure to the blades, but are at high risk due to the loss of habitat associated with wind energy infrastructure (Ellerbrok et al., 2022; Harris & Turbill, 2026). Some species seem to display attraction towards turbines for various reasons. For example, Cryan et al. (2014) documented bats making repeated close approaches to turbine towers, leading to the hypothesis that some tree-roosting bats may perceive turbines as potential tall structures associated with roosting. A study from Germany showed that bats actively approach turbines and perform song flights within the rotor-swept area, suggesting that turbines may function as potential sites for mating (Nagy et al., 2026). Facility scale lighting throughout the night is also known to increase bat activity near turbines (Larnoy et al., 2025). These responses depend on the habitat in which turbines are situated, weather conditions, insect abundance, seasonality, species-specific foraging strategies and sensory stimulations bats perceive in a wind farm (Arnett et al., 2008; Jonasson et al., 2024; Rydell et al., 2010b).

Our current knowledge of the drivers of bat activity and mortality at wind turbines is heavily skewed geographically towards Europe and North America (Alves et al., 2018; Bernard et al., 2014; Voigt et al., 2024). The Global South is home to a vast majority of bat species and is a rapidly emerging market for wind energy (Alves et al., 2018; RMI, 2026). India too, with the fourth highest installed wind capacity in the world, is home to 135 bat species (State of India’s Bats Project Team, 2025), but our knowledge of the impact of wind energy on bats is limited to carcass searches from two studies, in which only two carcass was identified to species level (Kumar et al. 2013; Kumara et al. 2022). As India is set to double its existing installed wind power capacity by 2030 (PIB, 2026), studies are urgently needed to monitor bat activity across seasons to identify when, where and which species of bats are most susceptible to collision with turbines. Such studies have the potential to guide site-specific curtailment and mitigation measures to minimize fatalities (Frick et al., 2026; Ravache et al., 2026; Whitby et al., 2024).

In this study, we aimed to fill this gap by investigating the correlates of bat activity in and around a wind farm located atop a plateau in the northern Western Ghats in India, a region that also has a protected bat species (Jayakumar & Chakravarty, 2025).

## Methods

### Study area

The study was conducted on Chalkewadi plateau (17.544139°, 73.842584°) of Satara district in the state of Maharashtra. This plateau is part of a network of open lateritic plateaus in the northern part of the Western Ghats biodiversity hotspot (Fig. 1). Chalkewadi plateau extends roughly 30 km in length, has an average width of 3.6 km and is situated at a mean elevation of 1137 m above sea level. The main habitats seen in the plateau area are rocky outcrops, grasslands, perennial ponds and seasonal streams and it also holds a diverse array of endemic species like *Aponogeton satarensis, Eriocaulon tuberiferum* and *Ncytibatrachus humayuni* (Karandikar et al., 2015; Watve, 2013). The plateau is bordered by the Sahyadri Tiger Reserve and Koyna River to the west and dams to the east. The plateau experiences annual rainfall exceeding 1600 mm, a majority of which occurs during the monsoon (June to September) and monthly average windspeed up to 16 m/s (Ahire et al., 2021; Holmukhe et al., 2022). The elevation, absence of large woody vegetation and high windspeeds makes the plateau suitable for installing wind turbines. The Chalkewadi Wind Farm which is one of the oldest and largest wind farms in India (Fig. 1), which has been operational for more than 20 years with almost 1000 turbines of hub height between 50-100m (Karandikar et al., 2015; Thaker et al., 2018).

**Fig. 1:**
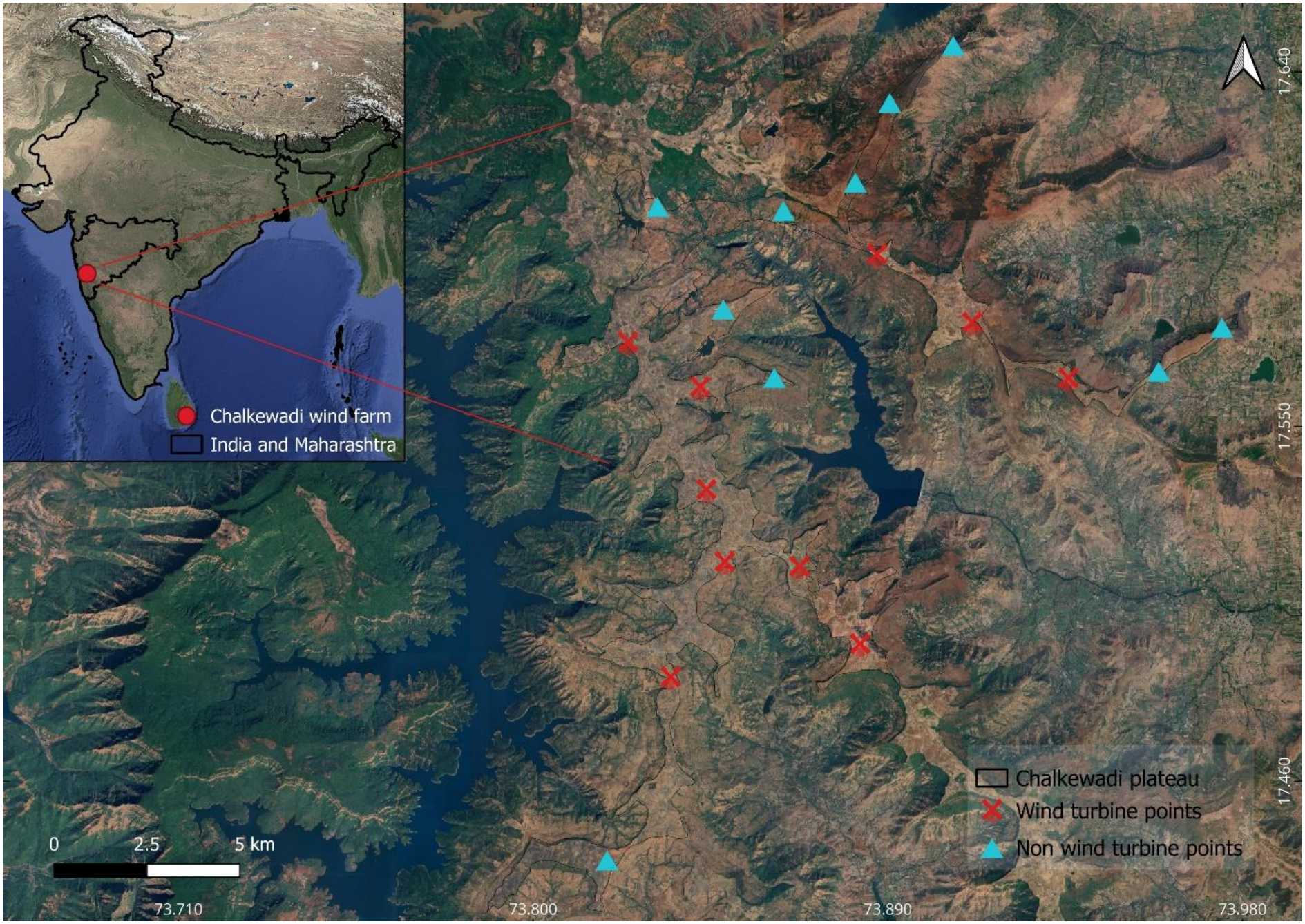
A map of the study area showing the wind turbine and non-wind turbine sampling points. The base maps are from Google satellite view..

### Acoustic sampling

We documented bat activity by systematically recording their echolocation calls during two seasons – early summer (February and March; hereafter “dry season”) and post-monsoon (September, October and November; hereafter “wet season”) in 2024. We randomly selected 20 sampling points on the plateau with 10 immediately in the vicinity of wind turbines (hereafter, “WT”) and 10 away from wind turbines (hereafter, “non-wind turbine” or, (“NWT”) using Google Earth. We ensured a minimum distance of 2 km between points and that every NWT point was at least 1 km away from a wind turbine. We had eight replicates across eight different nights at each sampling point in a season, totalling 320 replicates through the study. A single replicate involved recording bats for a continuous stretch of 15 minutes, typically within the first four hours after dusk (18:00-22:00h). In 25 of the 320 replicates, we sampled between 22:00 and 24:00h. We recorded bat calls using Echo Meter Touch 2 and Echo Meter Touch 2 Pro (Wildlife Acoustics, Maynard, USA) bat detectors connected to an Android device (POCO M2 in dry season and Samsung Galaxy M04 in wet season), capable of recording frequencies up to 128 kHz and 192 kHz during the dry and wet season respectively. As per the manufacturer’s specifications, both detectors have similar signal to noise ratio, sensitivity, and directionality between 15 and 60 kHz which covers most of our study species (https://www.wildlifeacoustics.com/products/echo-meter-touch-2-vs-echo-meter-touch-2-pro). Therefore, even though we used different detectors in different seasons due to logistical reasons, the choice of detector is unlikely to have caused major changes in detection across seasons. Multiple points were often sampled in a night. The recorder’s trigger sensitivity was set to medium to minimize the recording of noise while ensuring that bat calls were not missed.

### Covariate sampling

At each replicate we measured wind speed, temperature and relative humidity using a hand-held anemometer/thermometer (Amicisense GM816) and hygrometer (Dr. Care digital hygrometer in dry season and Amicisense AS-55 in wet season). Readings were taken at 5-minute intervals during each 15-minute acoustic recording and averaged to obtain a single value per replicate. We measured distance to forest and distance to nearest water body by calculating aerial distance using Google Earth. During the monsoon, the entire plateau gets filled with water forming small pockets of water throughout that are not detectable in satellite imagery. This might have caused a bias in the distance to water measurements.

### Call Analysis

We analysed all recordings using Raven Pro 1.6 (Cornell Lab of Ornithology, Ithaca, USA) in Hanning windows with a Fast Fourier Transform (FFT) size of 512. Call parameters such as Start Frequency (SF), End Frequency (EF), Duration (D) and Frequency of maximum Energy (FmaxE) were extracted from all clear echolocation pulses. Very faint pulses that did not lead to a call sequence were not measured. Species were identified from their echolocation calls by matching spectral structure and frequency parameters to published data on Indian bat calls (Chakravarty et al., 2020; Deshpande & Kelkar, 2015; Raman & Hughes, 2021; Shah & Srinivasulu, 2020; Srinivasulu et al., 2025). Some calls could not be identified to the species-level due to overlapping spectral structures or frequencies among multiple species. Such calls were grouped into ‘sonotypes’. We subdivided every 15-minute recording into 1-minute segments and documented the presence and absence of taxa (species and sonotypes) in each segment. By marking presence-absence in 1-minute segments (as opposed to counting the number of call sequences), we aimed to reduce overestimating the relative abundances of species that are especially vocal and detectable (Miller, 2001). We refer to the species presence with at least two clear pulses in a one-minute interval as a “detection” which served as a proxy for activity of the species.

### Statistical Analysis

We used the software R version 4.4.2 (R Core team, 2024) for all analyses. We examined the relationship between bat species richness and the presence of wind turbines using simple plots of means and 95% confidence intervals. Bat activity was quantified as the proportion of the 15-minute segments that contained a detection at three levels: i) all species, ii) separately for open and edge-space aerial foraging guilds (following Denzinger et al. 2016) and iii) each species. We categorised *Otomops wroughtoni*, *Nyctinomus aegyptiacus*, *Taphozous melanopogon/ Taphozous nudiventris* as open-space aerial foragers (hereafter, “open-space foragers” and *Hesperoptenus tickelli*, *Scotophilus heathii/Alionoctula ceylonicus*, *Alionoctula coromandra/Miniopterus fuliginosus* and *Alionoctula tenuis* as edge-space aerial foragers (hereafter, “edge-space foragers”) (Denzinger et al., 2016). All species were included in the species richness analysis but *Rhinolophus lepidus*, *Rhinolophus beddomei*, and *Myotis horsfieldii* were removed from all other analyses because of very few detections (Table 1). Species richness was calculated separately for areas with and without turbines as the total number of species detected at each sampling location during each season.

**Table 1:**
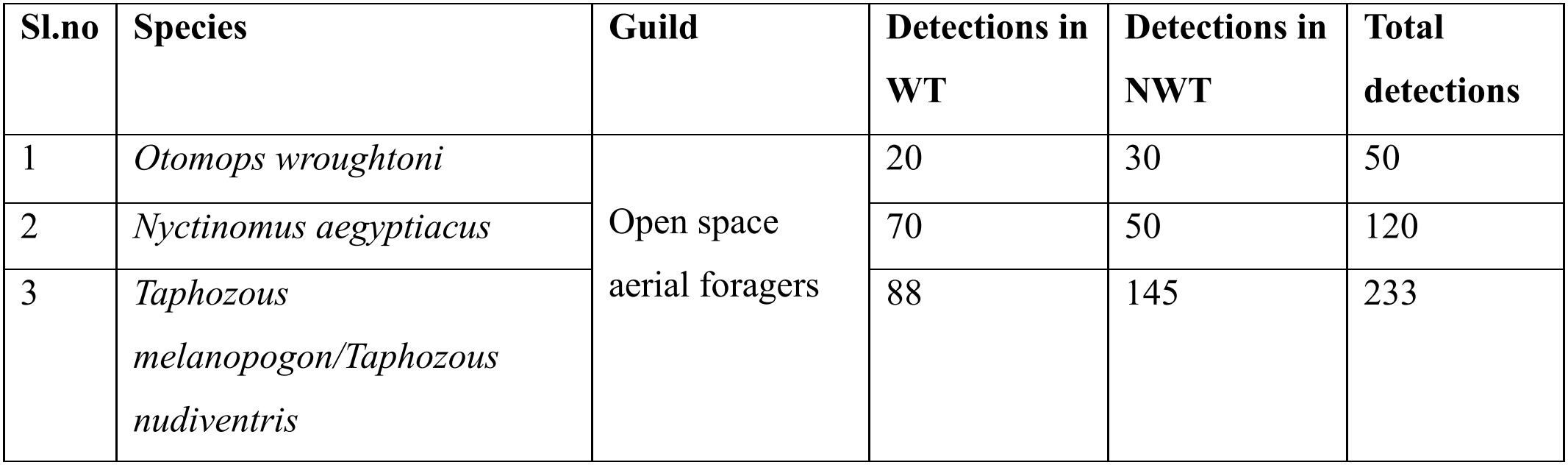
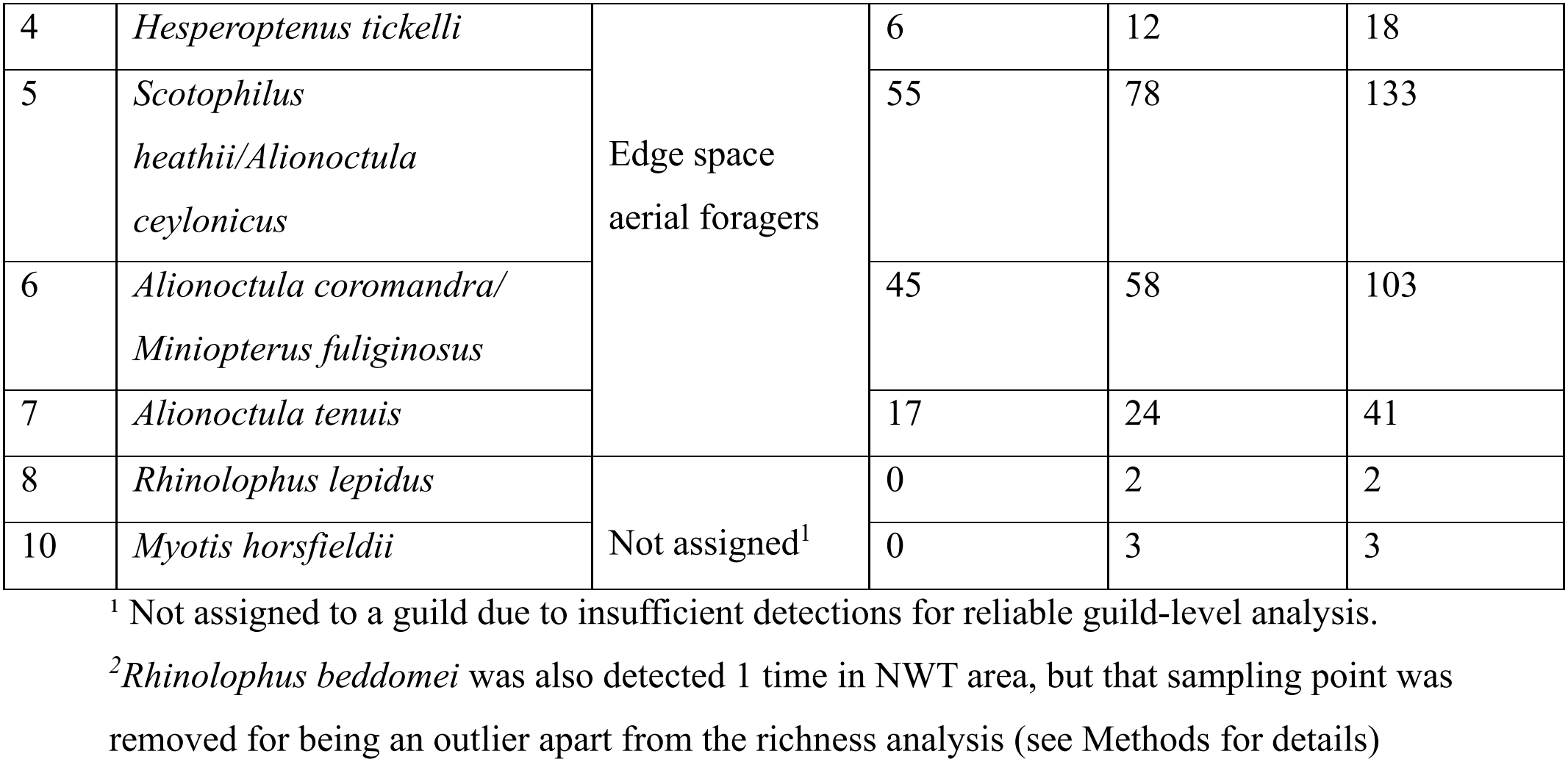
Total number of bat detections by species, guild, and area.

We excluded three sampling locations (two away from wind turbines and one near) from the analyses because they consistently exhibited exceptionally high levels of bat activity relative to all other sampling points (Fukui et al., 2006; Suksai & Bumrungsri, 2019). Both locations away from turbines were situated near cliffs where bats may have been roosting, while the location near wind turbines was adjacent to a water body leading to exceptionally high levels of activity. We also had to remove one replicate away from wind turbines because windspeed measurements were unavailable. The entire study was conducted on 82 nights over two seasons (dry and wet) amassing a total recording effort of 4,065 minutes with 2160 minutes in WT areas and 1950 minutes in NWT areas.

We used Generalized Linear Mixed Models (GLMMs) from the lme4 package (Bates et al., 2015) to investigate relationships between bat activity (frequency of detection), and the presence of wind turbines. All models that examined bat activity were fitted using a logit link function and binomial error distribution (Bolker et al., 2009). We included interactions between a) season (dry and wet) and sampling area (near wind turbines, ‘WT’ and away from turbines, ‘NWT’), and b) season and temperature to account for the possibility that habitat conditions and weather variables may affect bats differently in different seasons. Where guild was included as a predictor, we included an interaction among guild, sampling area, and season to assess whether open and edge foragers responded differently to the presence of turbines in different seasons. Additional interactions between guild and wind speed, and guild and distance to forest were included because wind conditions and proximity to forest are known to influence foraging guilds differently (Ellerbrok et al., 2024; Finch et al., 2020; Jantzen & Fenton, 2013). We standardized temperature, wind speed, humidity, time since sunset, distance to forest, and distance to water bodies to facilitate comparison of effect sizes among predictors (Schielzeth, 2010). Date and sampling location were kept as the random intercepts. All the models had “bobyqa” as the optimizer. The ‘bootMer’ function was used to obtain means and confidence interval estimates using bootstrapping with 1000 simulations. We used the DHARMA package (Hartig, 2020) to evaluate fit. Some of our models exhibited spatial and temporal autocorrelation, likely because bats are highly mobile and can move between neighbouring habitats within a single night. Since species home range sizes remain poorly documented in India, we could not fully account for this in our sampling design. Logistical constraints also limited our ability to increase the number of sampling points or the distance between them.

## Results

We recorded a total of 703 detections of 10 bat taxa (seven species and three sonotypes) in 4065 minutes of sampling (Table 1). Richness was higher in the wet season than in the dry season (Fig. 2). We did not find any evidence of a consistent difference in species richness in sites with and without wind turbines.

**Fig. 2:**
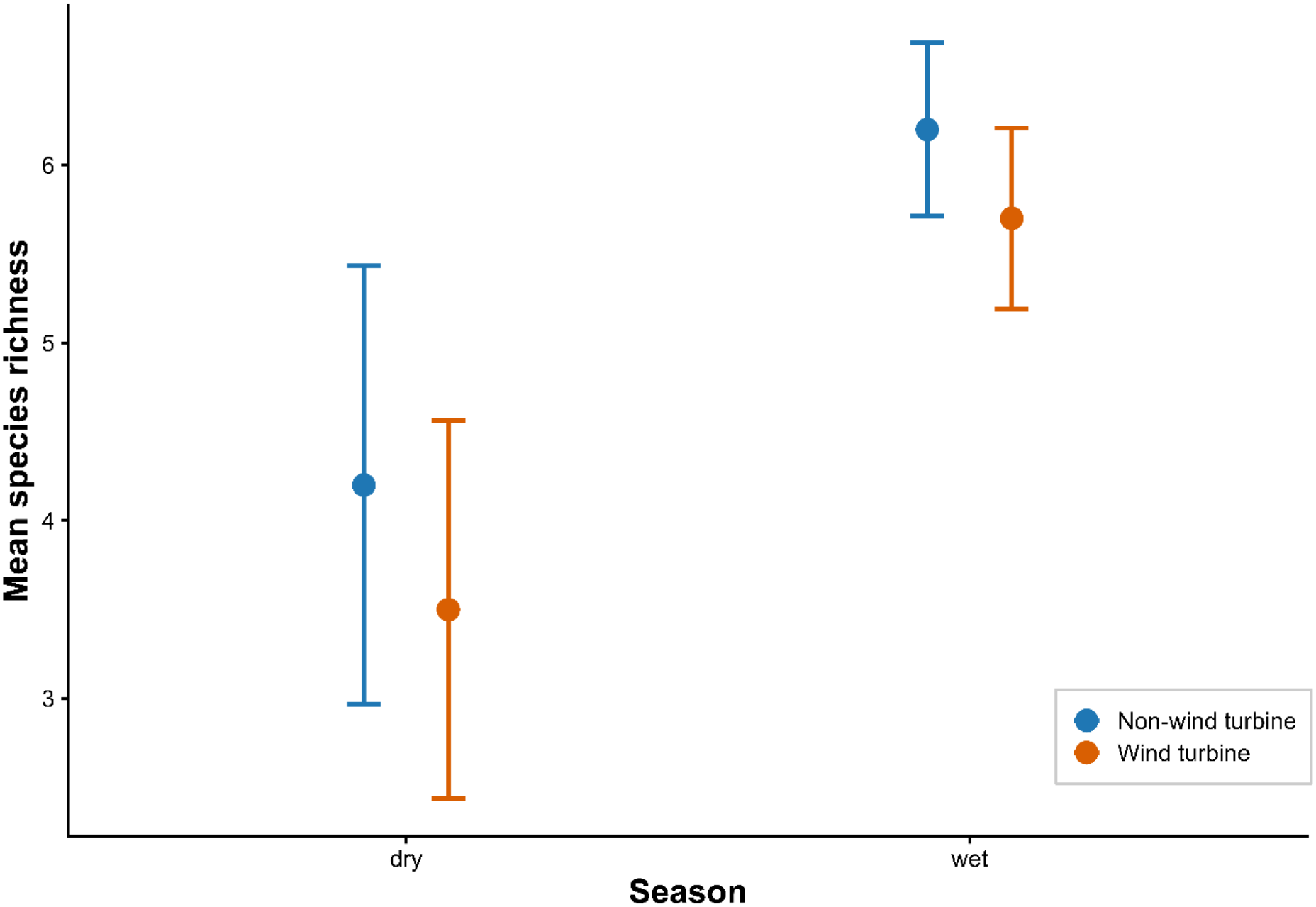
Species richness of bats (means ± 95% confidence intervals) recorded in wind turbine (WT) and non-wind turbine (NWT) areas across the dry and wet seasons.

Bat activity was similar (∼10% of 1 min intervals) in NWT areas in both seasons, despite the differences in richness (Fig. 3). Activity, however, decreased twofold in WT areas in the dry season (Fig. 3, Table S1). When we examined edge and open foraging guilds separately, we found that both guilds were less active in WT areas in the dry season, but the pattern was stronger for edge foraging bats (Fig. 4, Table S2). Species like *S. heathii/A. ceylonicus* and *N. aegyptiacus* were only active in the wet season (Fig. 5, Table S3 and S7). Both *A. coromandra/M. fuliginosus* and *A. tenuis* were less active in the WT than in NWT areas (Fig. 5, Table S5 and S6). Wind speed and time since sunset were negatively correlated with bat activity (Fig. 6, S1, S2 and S3, Table S1 and S2). We found that bat activity increased with temperature only during the wet season (Fig. 6 and S4, Table S1 and S2), and cold nights during the wet season had little to no activity.

**Fig. 3:**
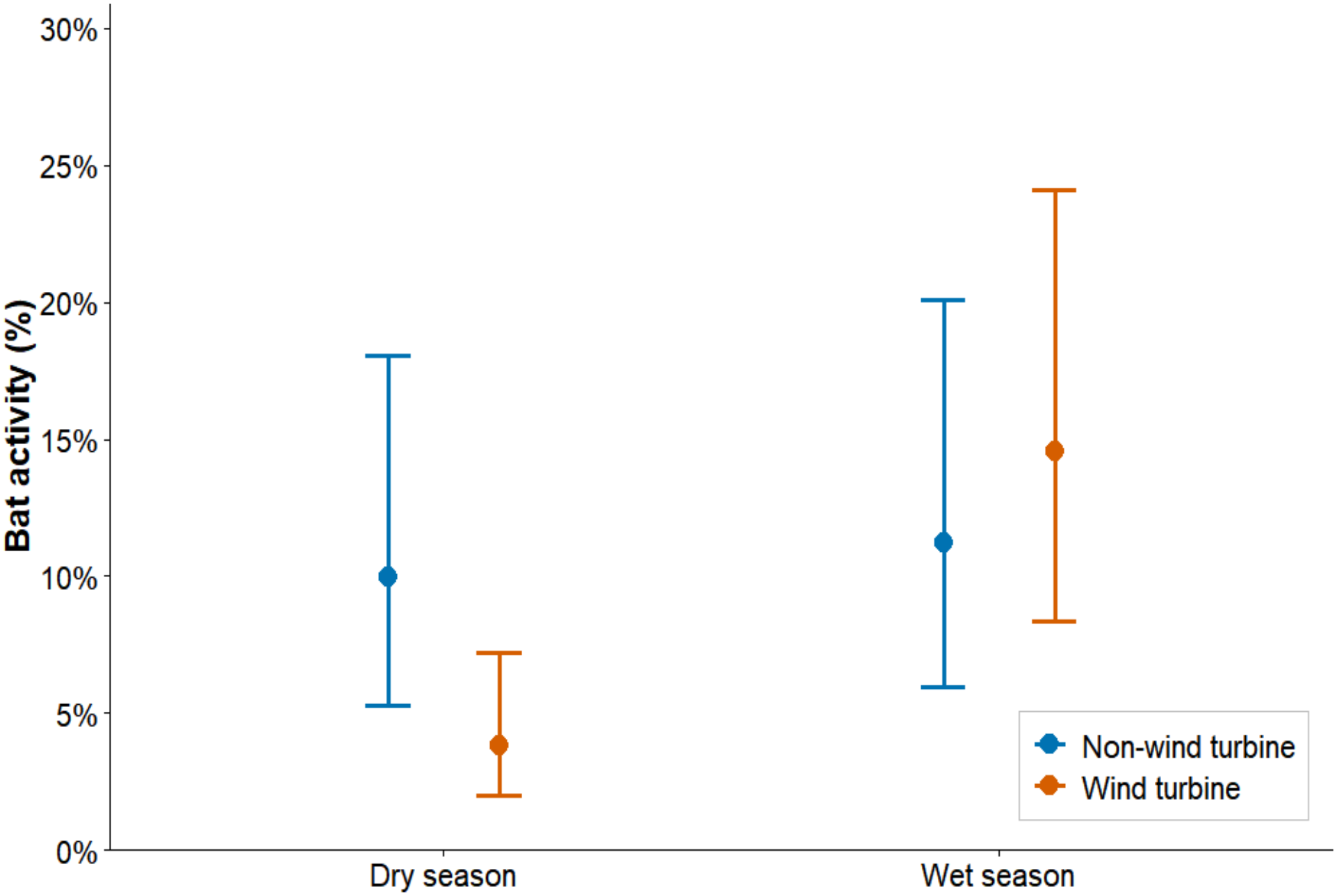
Predicted bat activity as the proportion of 1-minute intervals out of 15 (mean ± 95% confidence intervals) in wind turbine (WT) and non-wind turbine (NWT) areas across dry and wet seasons.

**Fig. 4:**
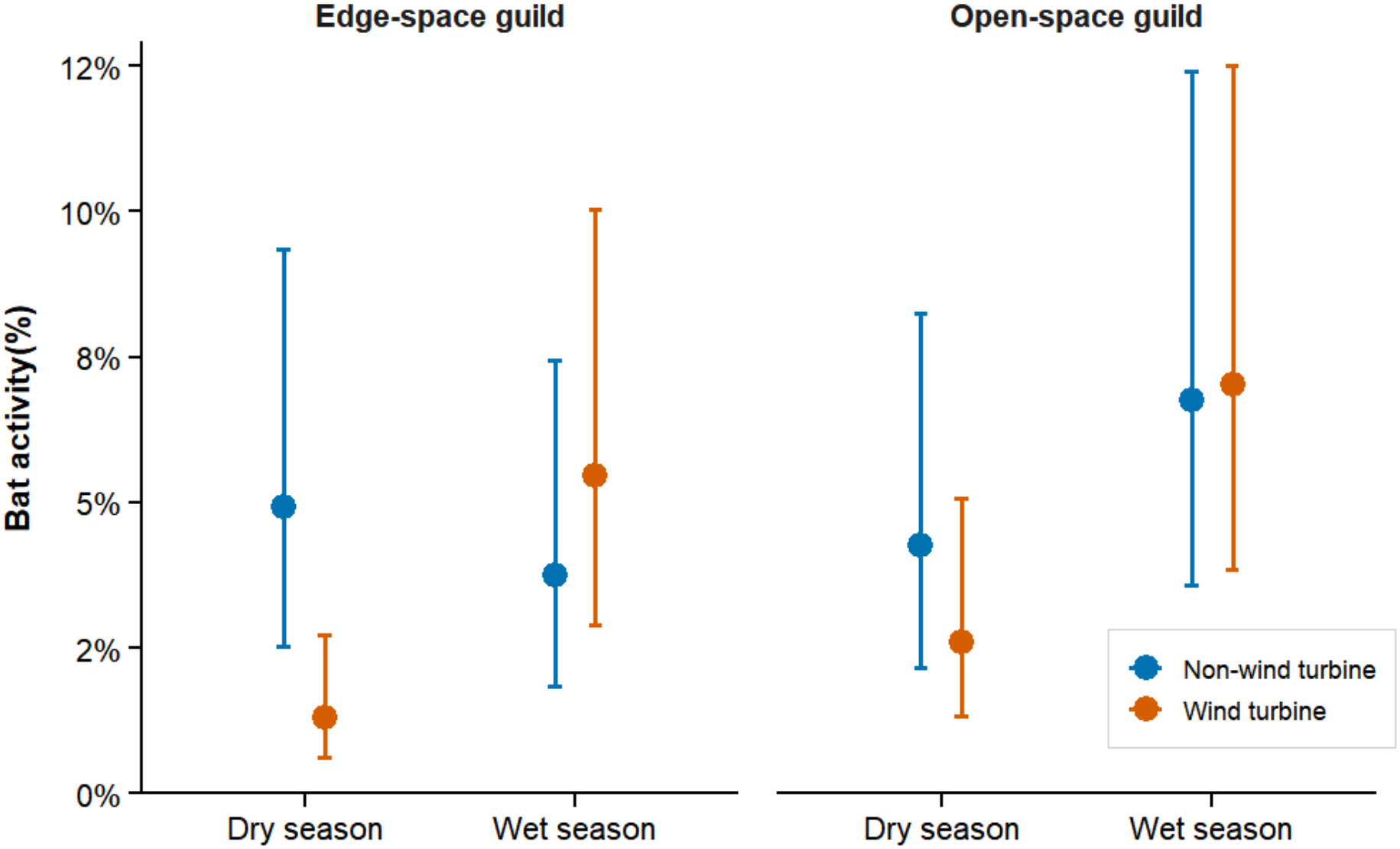
Predicted bat activity as the proportion of 1-minute intervals out of 15 (mean ± 95% confidence intervals) for open-space foraging and edge-space foraging guilds in wind turbine (WT) and non-wind turbine (NWT) areas during the dry and wet seasons.

**Fig. 5:**
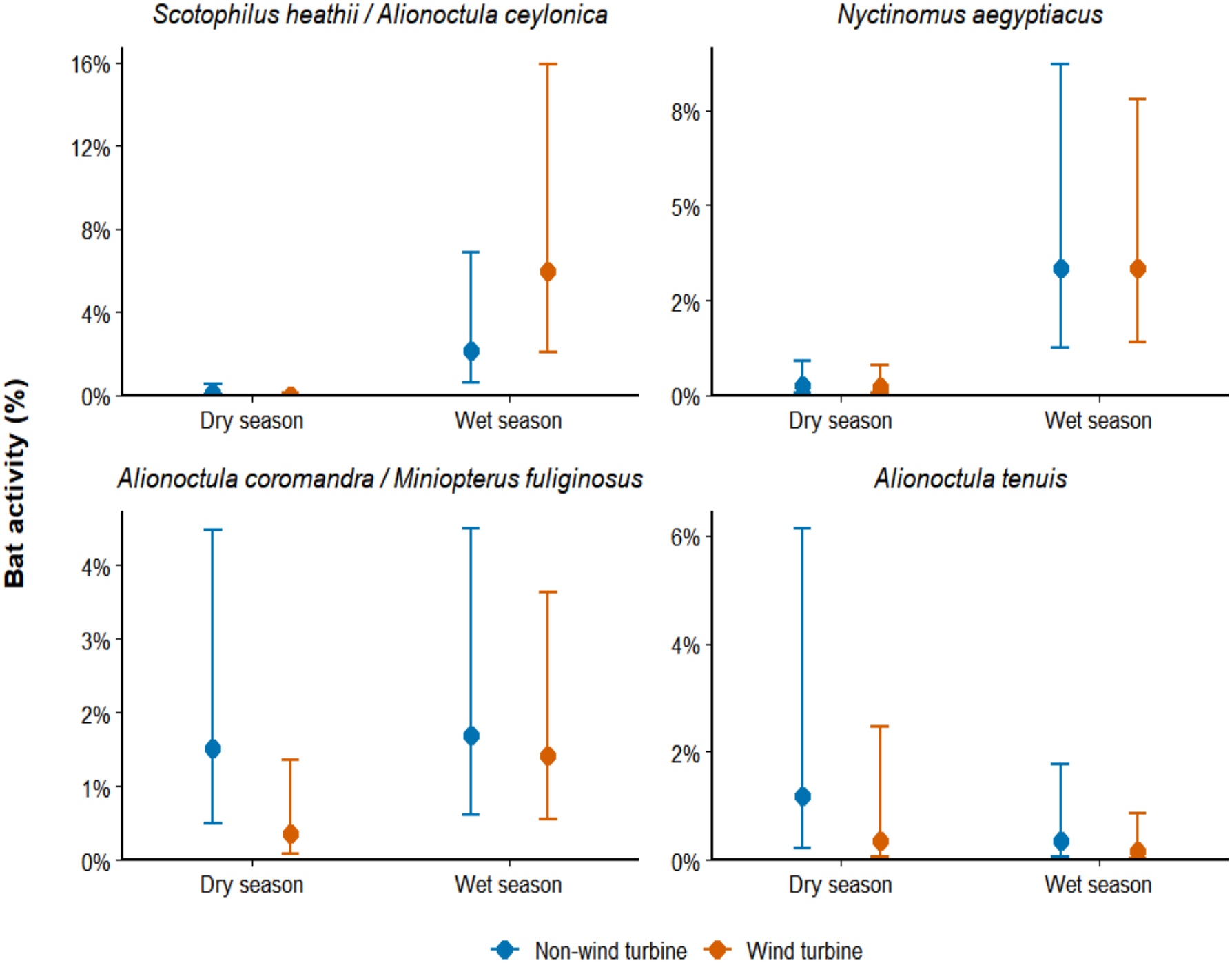
Predicted bat activity as the proportion of 1-minute intervals out of 15 (mean ± 95% confidence intervals) at species level in wind turbine (WT) and non-wind turbine (NWT) areas across dry and wet seasons.

**Fig. 6:**
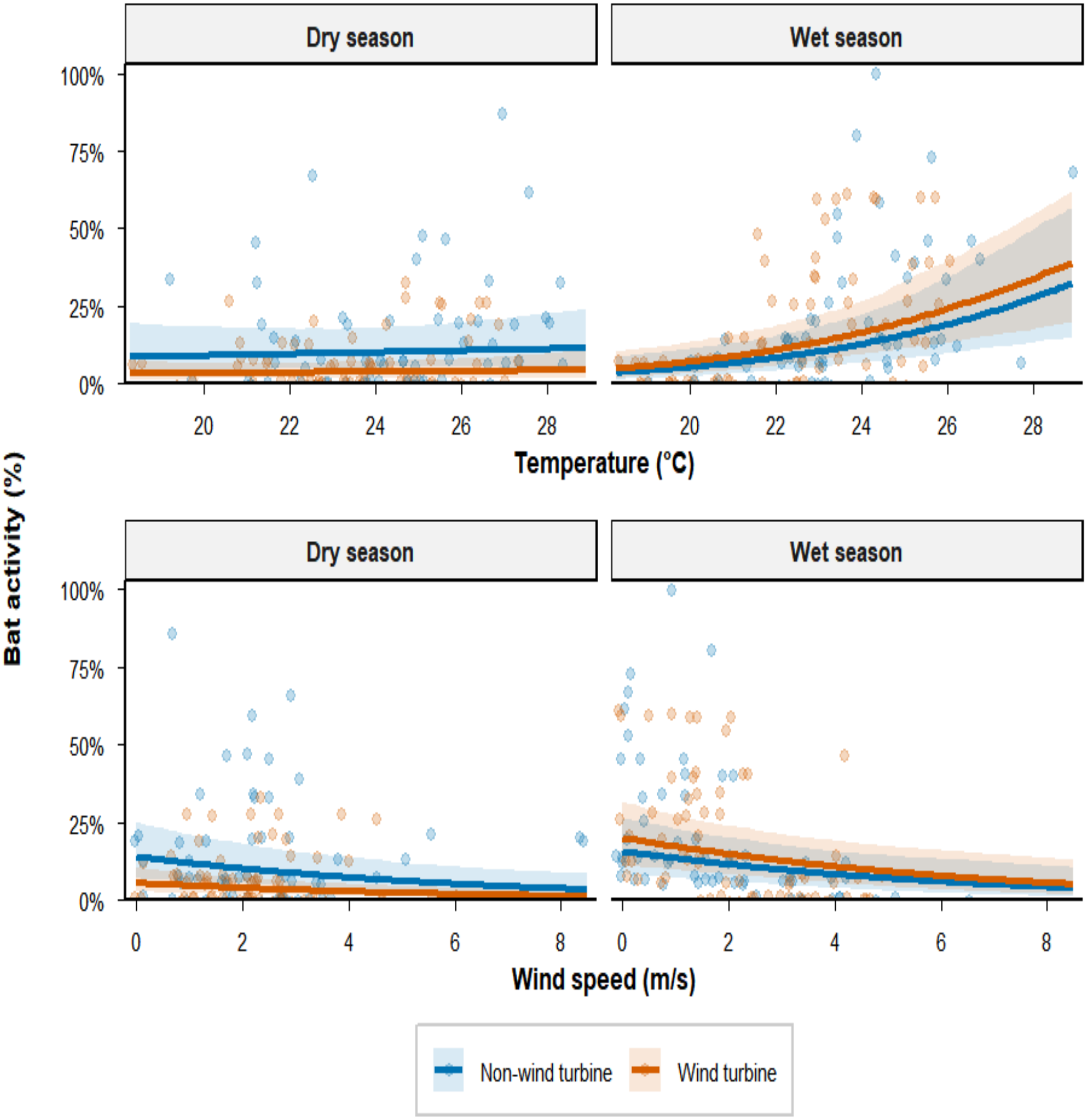
Predicted bat activity as the proportion of 1-minute intervals out of 15 (mean ± 95% confidence intervals) vs windspeed(m/s) and temperature (°C) in wind turbine (WT) and non-wind turbine (NWT) areas across dry and wet seasons

## Discussion

### Are areas with wind turbines being used by bats?

Bats may preferentially use or avoid wind turbines under different circumstances. We found evidence that bats were less active in the vicinity of wind turbines in the dry season, but continued to use those areas during the wet season. This pattern was primarily driven by edge space foragers such as *A. coromandra/M. fuliginosus* and *A. tenuis* that in the dry season, were less active in WT areas. This lack of activity may either be due to actual seasonal avoidance of wind turbines or because of a lack of available food resources in the vicinity of turbines in the dry season. Avoidance has frequently been associated with habitat modification and turbine-related disturbance, particularly where turbines are established within forest clearing and forest edges (Ellerbrok et al., 2022, 2024; Gaultier et al., 2023; Leroux et al., 2022; Reusch et al., 2022). Such habitat alterations may reduce bat activity by changing vegetation structure, foraging opportunities, and movement patterns. In our case, the wind farm is situated on a high-elevation plateau characterised by open landscapes with relatively sparse vegetation, indicating that bats may not have a reason to actively avoid the turbine areas. Because all our NWT sites were closer to the edges of the plateau, we speculate that edge foraging bats stayed at edges in the dry season perhaps due to greater availability of flying insects closer to forest edges. Open-space foragers like *T. melanopogon/T. nudiventris* showed similar activity levels between areas and seasons. Open-space foraging bats are adapted to exploit open habitats and commute over longer distances (Norberg and Rayner, 1987) which may be the reason for the relatively consistent activity across WT and NWT areas and between seasons.

Wind farms are known to fragment habitats and affect vegetation, which can cause a reduction in vegetation cover (Diffendorfer et al., 2019, 2022; Ma et al., 2023; Qin et al., 2022; Tang et al.,2017; Zhang et al., 2025). A reduction in vegetation can in turn reduce insect availability (Siemann et al., 1998), which may explain the reduced bat activity observed in WT areas during the dry season. Reduced bat activity and habitat use around wind turbines have been documented in both temperate and tropical systems (Barré et al., 2018; Gaultier et al., 2023). During the wet season, this landscape turns green due to the flowering of various annual plants (Arabhi & Nair, 2019; Watve, 2008). Such a strong seasonal change with higher humidity, and vegetation cover is expected to increase insect availability and abundance throughout the landscape (Anu et al., 2009; Haridas et al., 2016; Hou et al., 2010; Pati et al., 2025; Ragland & Kingsolver, 2008; Wolda, 1988). This increase in vegetation and hence insect abundance may explain the consistent bat activity in WT and NWT areas in the wet season (Bhalla et al., 2023; Blaise et al., 2022), as well as the higher species richness in the wet season. Similar seasonal increases in bat species richness and activity have been reported from other tropical open savanna ecosystems during the wet season (Gumede et al., 2025).

### Correlates of bat activity

We found that more species of bats, both edge and open foraging, remain active near wind turbines in the wet season. As a species’ activity is correlated with an increased risk of collision, (Peterson et al., 2021, 2025; Richardson et al., 2021; Sivault et al., 2026), mortality is expected to be higher during the wet season. This may pose drastic consequences for bat populations as because the wet season overlaps with the pup-rearing periods of most bat species in the region (Bates & Harrison, 1998). The key to finding a solution may be to identify the environmental conditions associated with the greatest bat activity and limiting turbine use at those times.

Bat activity increased with increasing temperature in the wet season, but not in the dry season. Bats were almost completely inactive at low temperatures in the wet season, but very active at warmer temperatures. A reason for this may be that, lower temperatures in the wet season (but not in the dry season) are also associated with higher wind speeds that are also unsuitable for bat activity (Arnett et al., 2015; Ellerbrok et al., 2024; Furey et al., 2026). At high windspeeds, foraging may be energetically less efficient due to difficulty in flying and manoeuvring (Furey et al., 2026; Pyke et al., 1977). Several studies from windfarms around the world have found a similar relationship to ours with temperature (Bhalla et al. 2023; Furey et al., 2026; Gorman et al. 2021; Schuster et al., 2015) and with wind speed (Arnett et al., 2015; Ellerbrok et al., 2024; Furey et al., 2026). An underlying driver of the relationship with temperature may be a lack of availability of insect prey at low temperatures. Insects, as ectothermic organisms, are highly sensitive to ambient temperature and increases in temperature generally promote emergence and flight activity (Wolda, 1988).

We also found that some bat species became less active in higher humidity. Both of these species *S. heathii/A. ceylonicus* and *N. aegyptiacus* were only active in the wet season, indicating that spells of lower humidity during the already humid wet season may be most suitable for these two species. Bats are known to become less active in highly humid conditions (Rojo Cruz et al., 2019). Humidity can cause attenuation of calls which reduces the effective range of echolocation, making prey detection and navigation difficult (Griffin, 1971; Lawrence & Simmons, 1982; Snell-Rood, 2012). The absence of this pattern in other bat species suggests that responses to humidity may be species-specific and influenced by differences in call structure and foraging strategy.

As expected, bat activity decreased with increasing time since sunset, suggesting that bat activity is concentrated during the early part of the night. Only *N. aegyptiacus* did not show this pattern. Similar patterns have been reported in previous studies, where bat activity typically peaks shortly after emergence from roosts and declines as the night progresses (Le Roux et al., 2014; Lilley et al., 2026). One possible reason for this is the temporal variation in prey availability as insect activity peaks around dusk shortly after sunset and bats often maximize foraging opportunities immediately after emergence in order to replenish energy reserves depleted during the daytime resting period (Le Roux et al., 2014; Rydell et al., 1996).

### Conservation implications

Our results indicate that bats may not be actively avoiding turbines in the study landscape, and several species actively forage around turbines particularly in the wet season. We also found that bats are most active soon after dusk, and on warmer nights with low wind speeds. Interestingly, these are circumstances that do not align with the conditions for greatest energy gain from the wind farm i.e. high wind speeds. We recommend that mitigation measures such as the curtailment practices can be focused on the wet season, in the period just after dusk on warmer nights with limited wind. We did find a carcass of *S. heathii* during the wet season even with limited search without accounting for searcher efficiency (Jayakumar, 2026). To better understand the scale of this problem in India, future studies should combine full-night acoustic monitoring with carcass searches, insect sampling and telemetry-based movement studies, since acoustic activity alone which is used here cannot distinguish between reduced foraging use and elevated collision risk near turbines. Given that our results show effects varying by season, by guild and by species, future work should prioritize multi-year, multi-seasonal monitoring across different Indian wind farm habitats: coastal, forested, agricultural and open landscapes. Whereas, in Chalkewadi Wind Farm, carcass searches and activity monitoring can be further intensified during the wet season.

In India, environmental impact assessments are not mandatory for wind energy projects but the costs may be high. Such landscapes have bat species such as *Otomops wroughtoni*, a species we found in this study which have maximum protection according to the country’s laws (The Wildlife (Protection) Act, 1972). As India continues to expand its renewable energy infrastructure, incorporating bat conservation into wind energy planning will be essential to balance climate goals with biodiversity conservation.

