## Supplementary file for "Seasonal and weather-related patterns of bat activity highlight periods of potential collision risk in a tropical wind farm"

**Table S1: Model summary of total bat activity model**

| Fixed effect | Estimate | Std. Error |
|---|---|---|
| Intercept | -2.18568 | 0.34216 |
| seasonwet | 0.10742 | 0.36189 |
| areawt | -1.03016 | 0.47361 |
| temperature | 0.07183 | 0.13914 |
| humidity | -0.16961 | 0.19032 |
| windspeed | -0.26088 | 0.09035 |
| time since sunset | -0.38831 | 0.07237 |
| distance from forest | 0.27551 | 0.17706 |
| distance from water | 0.18630 | 0.22595 |
| seasonwet:areawt | 1.34520 | 0.24859 |
| seasonwet:temperature | 0.47701 | 0.18989 |

**Table S2: Model summary of guild level models**

| Fixed effects | Estimate | Std. Error |
| --- | --- | --- |
| Intercept | -3.58842 | 0.34319 |
| guildedge | -0.69059 | 0.24710 |
| areanwt | 0.47966 | 0.46917 |
| seasonwet | 1.01742 | 0.38867 |
| windspeed | -0.33237 | 0.09581 |
| time since sunset | -0.35560 | 0.06804 |
| temperature | 0.22616 | 0.10098 |
| humidity | -0.07494 | 0.18990 |
| distance from forest | 0.39640 | 0.17414 |
| distance from water | 0.19530 | 0.21448 |
| guildedge:areanwt | 0.85118 | 0.30908 |
| guildedge:seasonwet | 0.43166 | 0.29429 |
| areanwt:seasonwet | -0.53216 | 0.27587 |
| guildedge:windspeed | 0.04100 | 0.10403 |
| guildedge:distance from forest | -0.15082 | 0.08459 |
| guildedge:areanwt:seasonwet | -1.19912 | 0.38375 |

**Table S3: Model Summary of *Nyctinomus aegyptiacus***

| Fixed effects | Estimate | Std. Error |
| --- | --- | --- |
| Intercept | -5.9026 | 0.6253 |
| seasonwet | 2.5398 | 0.8281 |
| areawt | -0.1175 | 0.6225 |
| humidity | -0.8457 | 0.3806 |
| temperature | -0.1206 | 0.3368 |
| windspeed | -0.3438 | 0.2124 |
| Time since sunset | 0.2074 | 0.1505 |
| distance from forest | 0.1961 | 0.2046 |
| distance from water | 0.2667 | 0.2292 |
| seasonwet:areawt | 0.1589 | 0.6086 |
| seasonwet:temperature | 0.7035 | 0.4204 |

**Table S4: Model Summary of *Taphozous melanopogon/Taphozous nudiventris***

| Fixed effect | Estimate | Std. Error |
| --- | --- | --- |
| Intercept | -3.5186316 | 0.5679990 |
| seasonwet | -0.1266231 | 0.6269094 |
| areawt | -0.6429194 | 0.7539609 |
| humidity | 0.2943561 | 0.3356254 |
| tempearture | 0.0009067 | 0.2345769 |
| windspeed | -0.4407603 | 0.1469447 |
| time since sunset | -0.5553571 | 0.1216221 |
| Distance from forest | 0.5887285 | 0.2899264 |
| Distance from water | 0.1443735 | 0.3594573 |
| seasonwet:areawt | -0.0249185 | 0.3946541 |
| seasonwet:temperature | -0.0243519 | 0.3054363 |

**Table S5: Model summary of *Alionoctula tenuis***

| Fixed effect | Estimate | Std. Error |
| --- | --- | --- |
| Intercept | -4.30474 | 0.72536 |
| seasonwet | -1.27479 | 0.92268 |
| areawt | -1.18563 | 0.97058 |
| humidity | 0.49273 | 0.47797 |
| temperature | 0.02042 | 0.29077 |
| windspeed | -0.55904 | 0.27933 |
| time since sunset | -0.68372 | 0.21322 |
| distance from forest | 0.09261 | 0.34523 |
| distance from water | 0.52003 | 0.45669 |
| seasonwet:areawt | 0.52239 | 0.74587 |
| seasonwet:temperature | -0.04539 | 0.40537 |

**Table S6: Model summary of *Alionoctula coromandra/Miniopterus fuliginosus***

| Fixed effect | Estimate | Std. Error |
| --- | --- | --- |
| Intercept | -4.12549 | 0.54647 |
| seasonwet | 0.06580 | 0.69421 |
| areawt | -1.43262 | 0.71340 |
| humidity | 0.21040 | 0.34334 |
| temperature | 0.49425 | 0.27564 |
| windspeed | -0.11161 | 0.16518 |
| time since sunset | -0.37384 | 0.14235 |
| distance from forest | 0.17652 | 0.21644 |
| distance from water | 0.58140 | 0.29236 |
| seasonwet:areawt | 1.31550 | 0.56611 |
| seasonwet:temperature | 0.07995 | 0.33682 |

**Table S7: Model Summary of *Scotophilus heathii/Alionoctula ceylonicus***

| Fixed effect | Estimate | Std. Error |
|---|---|---|
| Intercept | -6.6594 | 0.8285 |
| seasonwet | 2.8215 | 1.0209 |
| areawt | -2.2657 | 0.7748 |
| humidity | -2.3446 | 0.5225 |
| temperature | -0.2713 | 0.3541 |
| Windspeed | -0.0380 | 0.2424 |
| time since sunset | -1.3768 | 0.2069 |
| distance from forest | -0.1217 | 0.2801 |
| distance from water | 0.3226 | 0.2977 |
| seasonwet:areawt | 3.3948 | 0.6431 |
| seasonwet:temperature | 1.1513 | 0.4528 |

Figure S1*:* Predicted bat activity as the proportion of 1-minute intervals out of 15 (mean ± 95% confidence intervals) vs time since sunset(hrs) in wind turbine (WT) and non-wind turbine (NWT) areas across dry and wet seasons

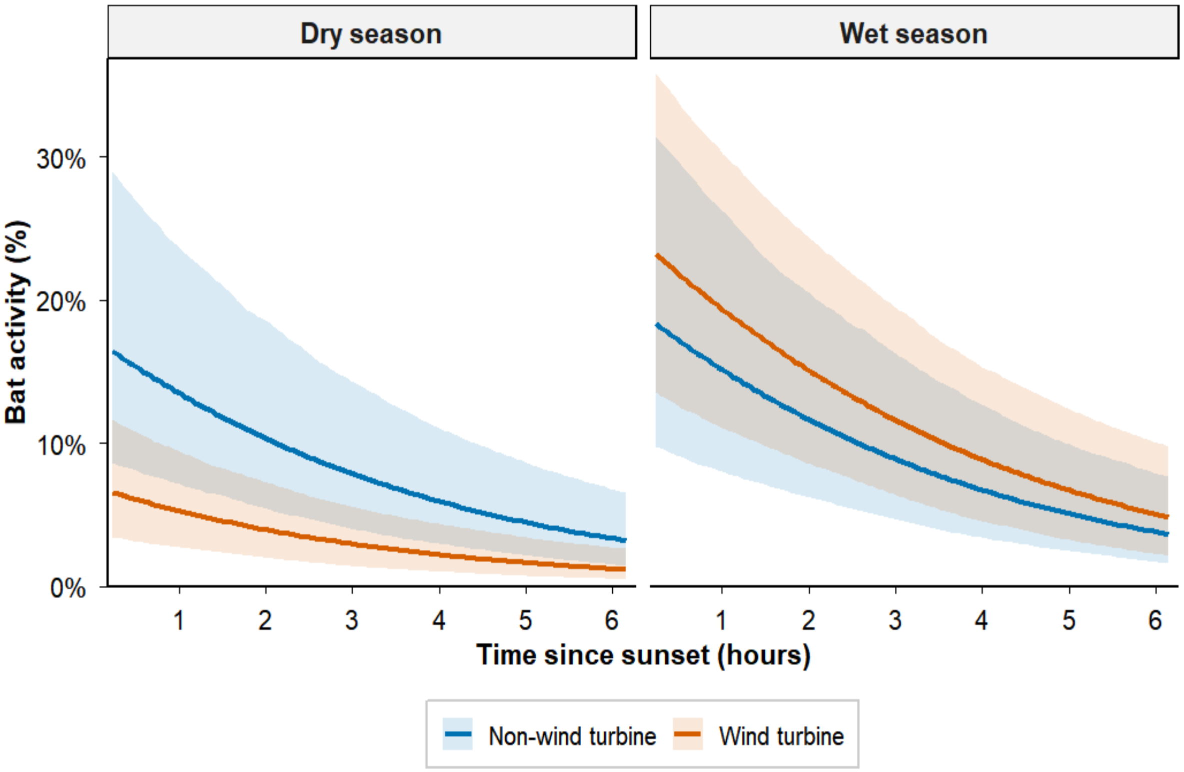

Figure S2*:* Predicted bat activity as the proportion of 1-minute intervals out of 15 (mean ± 95% confidence intervals) vs windspeed (m/s) in wind turbine (WT) and non-wind turbine (NWT) areas across dry and wet seasons

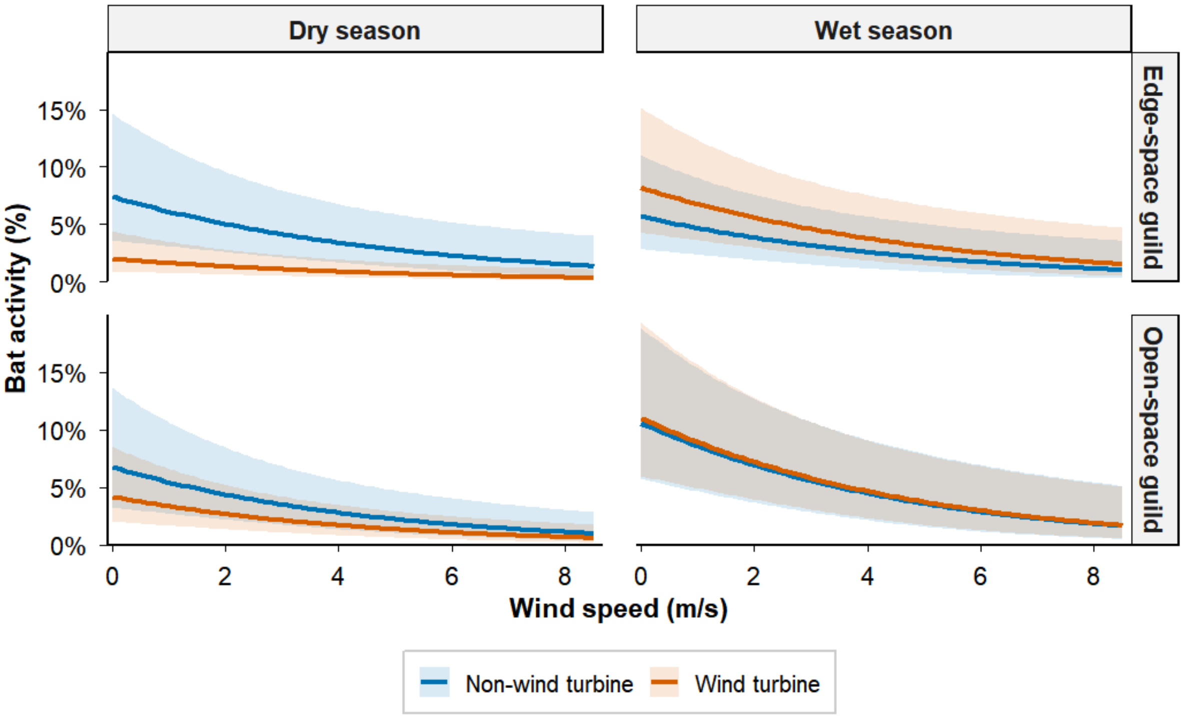

Figure S3*:* Predicted bat activity as the proportion of 1-minute intervals out of 15 (mean ± 95% confidence intervals) vs windspeed(m/s) in wind turbine (WT) and non-wind turbine (NWT) areas across dry and wet seasons

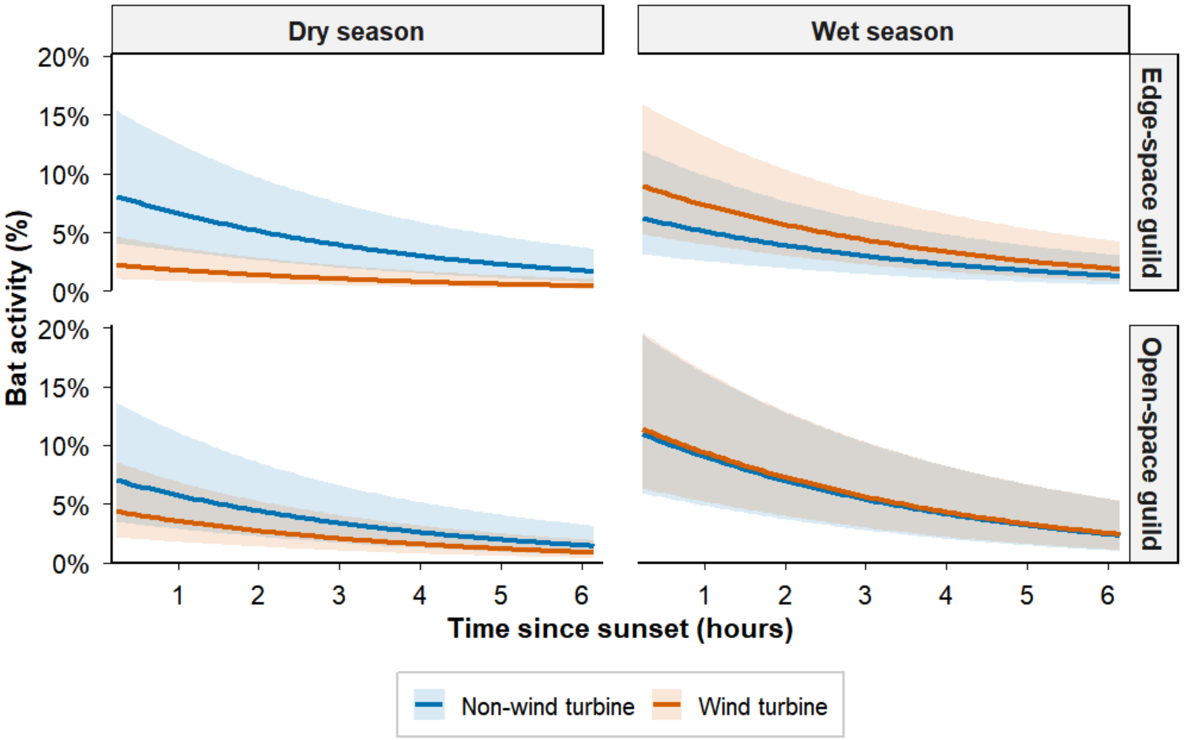

Figure S4: Predicted bat activity as the proportion of 1-minute intervals out of 15 (mean ± 95% confidence intervals) vs temperature (°C) in wind turbine (WT) and non-wind turbine (NWT) areas across dry and wet seasons

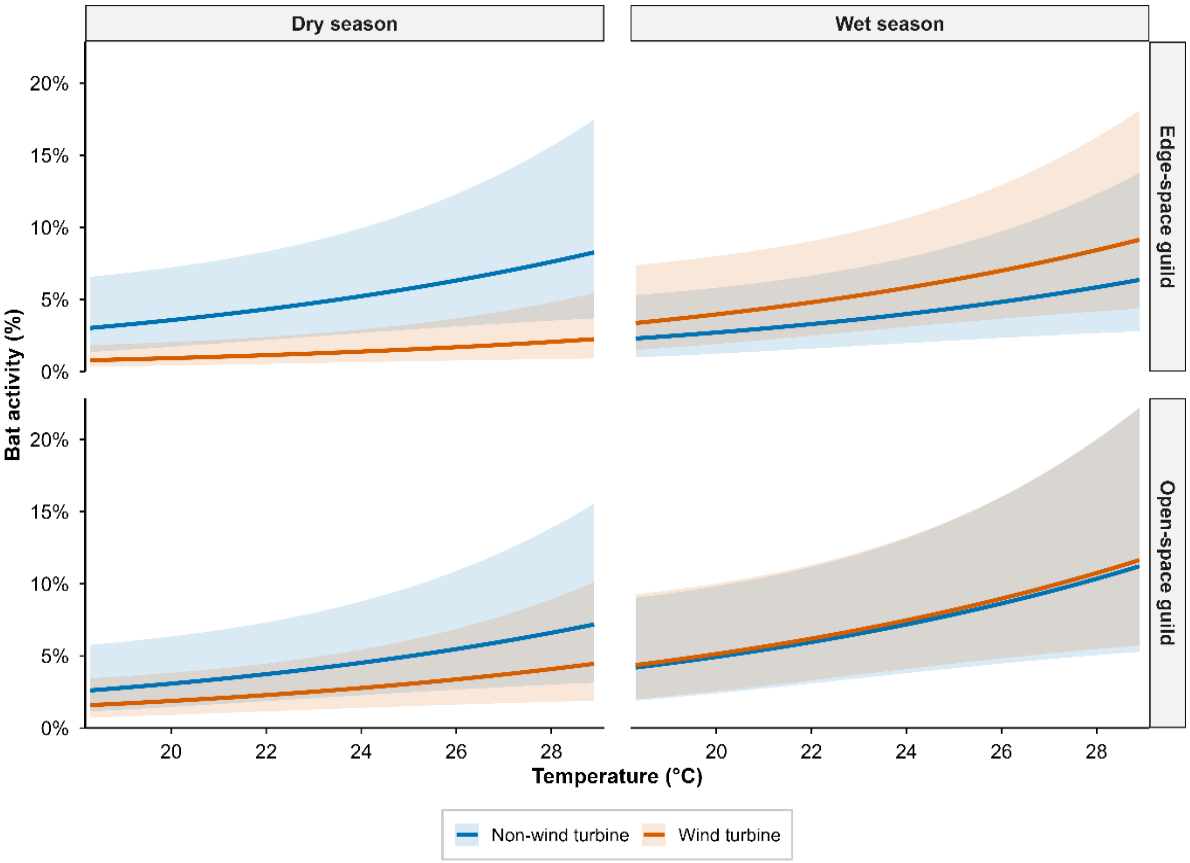

Figure S5: Predicted bat activity as the proportion of 1-minute intervals out of 15 (mean ± 95% confidence intervals) vs Distance from forest (km) in wind turbine (WT) and non-wind turbine (NWT) areas across dry and wet seasons

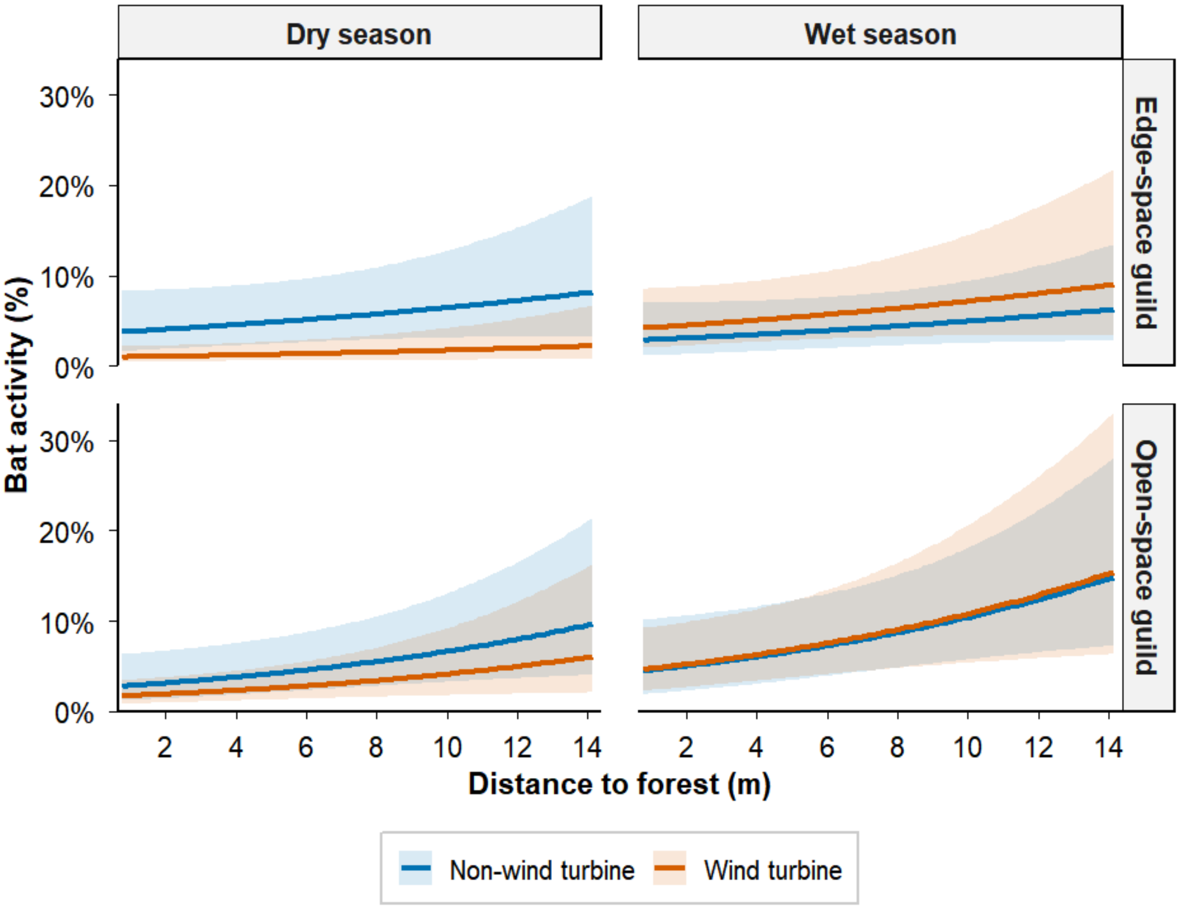

Figure S6: Predicted bat activity as the proportion of 1-minute intervals out of 15 (mean ± 95% confidence intervals) for *Taphazous melanopogon/Taphozous nudiventris* in wind turbine (WT) and non-wind turbine (NWT) areas across dry and wet seasons

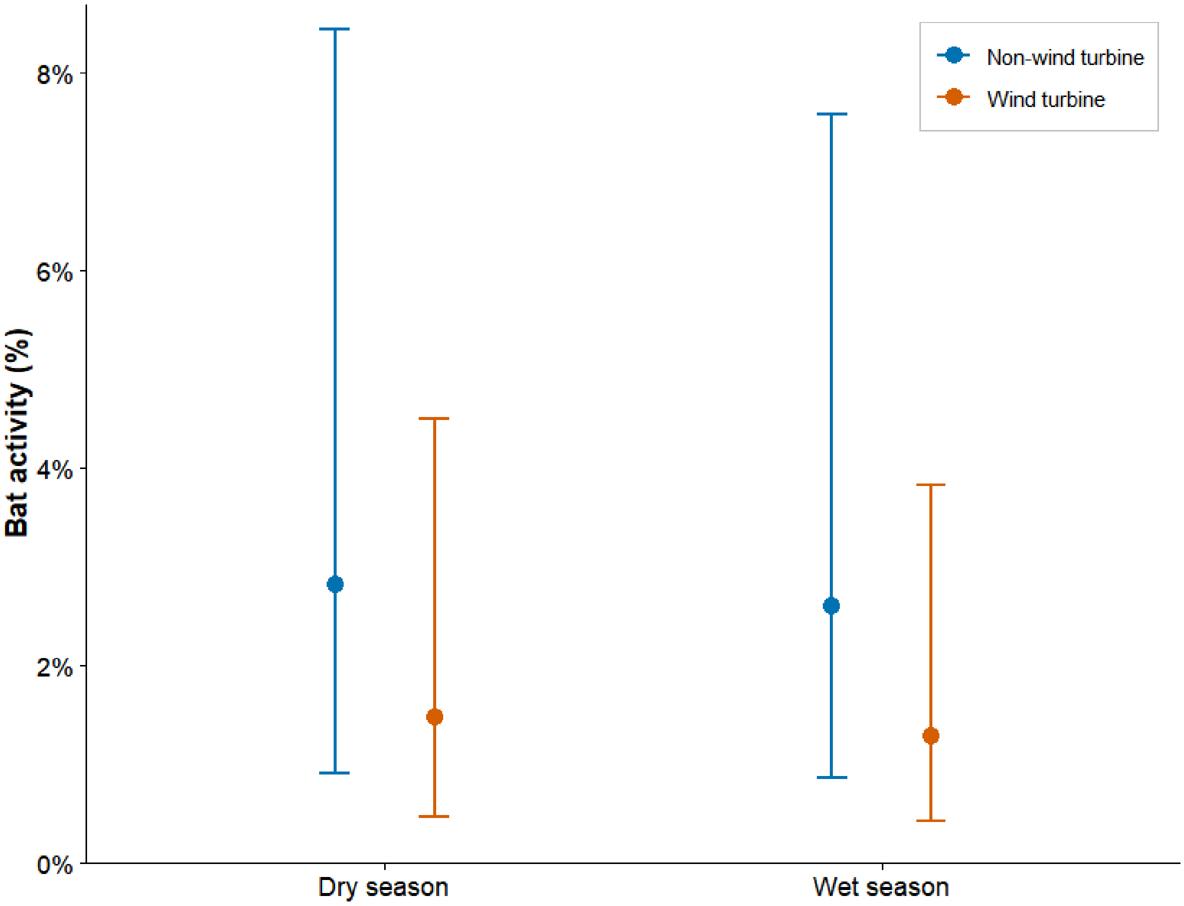
